# Uneven mutational input lowers the effective dimensionality of stabilizing selection

**DOI:** 10.64898/2026.12.06.771808

**Authors:** Haoran Cai

## Abstract

How many dimensions of stabilizing selection effectively act on an organism? Because pleiotropic mutations are filtered by their total fitness cost across all traits they affect, selection on one trait can purge variation in others. Here we show that this indirect purging can make direct stabilizing selection on a trait strikingly redundant: selection strong enough to reduce a trait’s genetic variance substantially on its own can add little further reduction once the other traits are under selection, because the mutations supplying its variation already incur large costs elsewhere. We call this phenomenon pleiotropic shadowing. It does not require mutational or genetic covariance: even when traits are uncorrelated and equally selected, unequal mutational input allows selection on high-input traits to shadow direct selection on lower-input ones. Shadowing of individual traits does not, however, make selection low-dimensional by itself. To quantify how many selection dimensions are needed to constrain standing variation, we define the effective dimensionality of stabilizing selection as the minimum rank of a reduced selection matrix that preserves the equilibrium genetic variance within a specified tolerance. Across mutationally independent traits, uneven mutational input lowers the fraction of dimensions required but, unless mutational variance is extremely heavy-tailed, effective dimensionality still grows linearly with trait number. Determining how many dimensions of stabilizing selection act on a complex phenotype, and which traits or trait combinations are effectively under selection, therefore requires knowing how mutational input is distributed across traits.

## Introduction

Organisms comprise countless traits, and stabilizing selection appears pervasive across the phenotype (Hodgins-Davis et al., 2015; Sanjak et al., 2018; Groen et al., 2020) even while substantial genetic variation persists. If selection acted independently on each trait, the combined selective load would be overwhelming (Barton, 1990; Zhang and Hill, 2003; Johnson and Barton, 2005). Pleiotropy provides the classical resolution: because a mutation’s fate depends on its total fitness cost across all traits it affects (Lande, 1980; Turelli, 1985; Simons et al., 2018), selection against the same mutations filters variation across many traits at once without imposing an independent selective burden on every trait. As a result, even an effectively neutral trait can experience *apparent stabilizing selection*: it harbors little genetic variation because the mutations affecting it are purged through their fitness costs on other traits (Barton, 1990; Keightley and Hill, 1990; Kondrashov and Turelli, 1992; McGuigan et al., 2011). More generally, direct and pleiotropic selection jointly shape mutation–selection balance (Zhang and Hill, 2002), so that apparent stabilizing selection on a focal trait can be substantially stronger than direct selection on that trait alone (Zhang and Hill, 2003).

Building on these models, we focus on the marginal effect of direct selection: how much additional reduction in genetic variance does direct selection on a focal trait cause once selection on the other traits is already acting? We call direct selection *pleiotropically shadowed* when it would substantially reduce the focal trait’s genetic variance in isolation but causes little further reduction in the presence of selection on the other traits, because the mutations contributing that variance are already selected against through their pleiotropic effects. Under comparable strengths of selection, traits or trait combinations that receive larger mutational effects expose mutations to greater fitness costs and should therefore carry more of the selective filtering. Because mutational variance is empirically highly uneven across the phenotype—varying widely among traits and concentrating along particular trait combinations (Landry et al., 2007; Farhadifar et al., 2016; Davies et al., 2016; Hine et al.,2018)—selection on high-input traits or trait combinations may routinely shadow direct selection on lower-input ones.

Shadowing of individual traits raises a broader question about the phenotype as a whole: how many independent dimensions of stabilizing selection are actually needed to constrain standing genetic variation? Dimensionality has long been central to Fisher’s geometric model, where increasing the number of independently optimized dimensions can slow adaptation—the “cost of complexity” (Fisher, 1930; Orr, 2000; Welch and Waxman, 2003)—yet the dimensions that matter for evolution need not match measured traits one-to-one when phenotypic networks map many mutable parameters onto fewer optimized functions (Martin, 2014). Pleiotropic filtering suggests a further possibility: the number of selection dimensions needed to preserve the equilibrium genetic covariance matrix *G* could be far smaller than the number of fitness-relevant traits themselves. Preserving *G* when selection is relaxed on many traits at once is a stricter requirement than doing so one trait at a time, because traits that contribute little individually can still carry a substantial share of selective filtering collectively. Whether uneven or developmentally structured mutational input substantially reduces the effective dimensionality of selection—or can even keep it bounded as phenotypic complexity grows—remains unclear.

These ideas directly affect how we interpret empirical measures of constraint. The ratio of standing to mutational variance, *V*_*G*_/*V*_*M*_, approximates how long mutations affecting a trait persist (Houle et al., 1996), and it (or its inverse, *V*_*M*_ /*V*_*G*_) is widely used as an index of apparent stabilizing selection (McGuigan et al., 2014a; Hodgins-Davis et al., 2015; Huang et al., 2016; Balogun et al., 2026; Li and Liu, 2026; Cai, 2026). As the term *apparent* acknowledges, low *V*_*G*_/*V*_*M*_ can arise from direct selection on the trait, from pleiotropic selection on other traits, or from both (Barton, 1990;

Kondrashov and Turelli, 1992). The same interpretive challenge extends to multivariate comparisons of standing (G) and mutational (M) covariance matrices. In the *Drosophila* wing, M and G align closely (Houle et al., 2017), and selection on wing size alone reproduces broad features of that alignment (Cai, 2026). Size, however, is only one of many wing traits. This raises two questions: what do G and M reveal about selective filtering of wing shape, beyond the filtering explained by selection on size alone, and how strongly could direct selection on shape be shadowed by selection on size?

Here we address these questions in four steps. We first use a two-trait model to determine when direct selection on a trait is shadowed by selection on another, and then extend the analysis to heterogeneous mutational effects across many traits under mutation–selection–drift balance. Next, we examine how the effective dimensionality of selection scales with phenotypic complexity. Finally, we generalize the *V*_*G*_/*V*_*M*_ ratio from individual traits to trait combinations to determine what standing and mutational covariances can and cannot reveal about selection, using the *Drosophila* wing as an empirical test case.

## Results

### 1. Pleiotropic selection can shadow direct stabilizing selection

Consider two additive traits, *X* and *Y*, under stabilizing selection around an optimal phenotype at (*X, Y* ) = (0, 0),

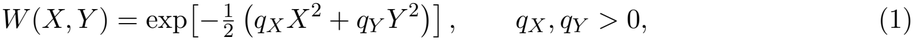

where *q*_*X*_ and *q*_*Y*_ set the strength (curvature) of stabilizing selection on each trait. Selection on one trait can remove variation from another whenever the same mutations affect both. Consider first a focal locus whose mutational effects vary in magnitude and sign along a fixed, locus-specific pleiotropic direction *β* = (*A, b*) ^*⊤*^ (Fig. 1A, dark blue arrow). Let

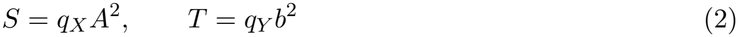

denote the selective cost scales incurred through *X* and *Y* . Under the classical Gaussian allelic approximation for freely recombining loci under weak selection (Lande, 1980; Appendix A), the equilibrium contribution of this locus to the genetic covariance matrix, *G*(*q*_*X*_, *q*_*Y*_ ), and to the *Y* -variance, *G*_*YY*_ (*q*_*X*_, *q*_*Y*_ ), satisfies

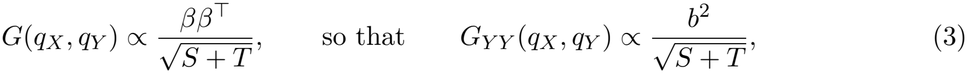

with a proportionality constant set by mutation. Because only squared effects enter the fitness cost in eq. (1), a locus with direction (*A*, −*b*) ^*⊤*^ incurs the same cost, so the results below do not depend on whether effects on the two traits have the same or opposite signs. Holding mutation and *q*_*X*_ fixed, adding direct selection on *Y* multiplies *G*_*YY*_ by [*S*/(*S* + *T* )]^1*/*2^, removing a fraction

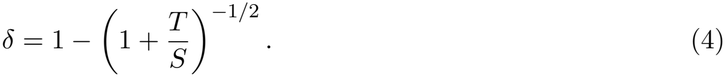

**Figure 1:**
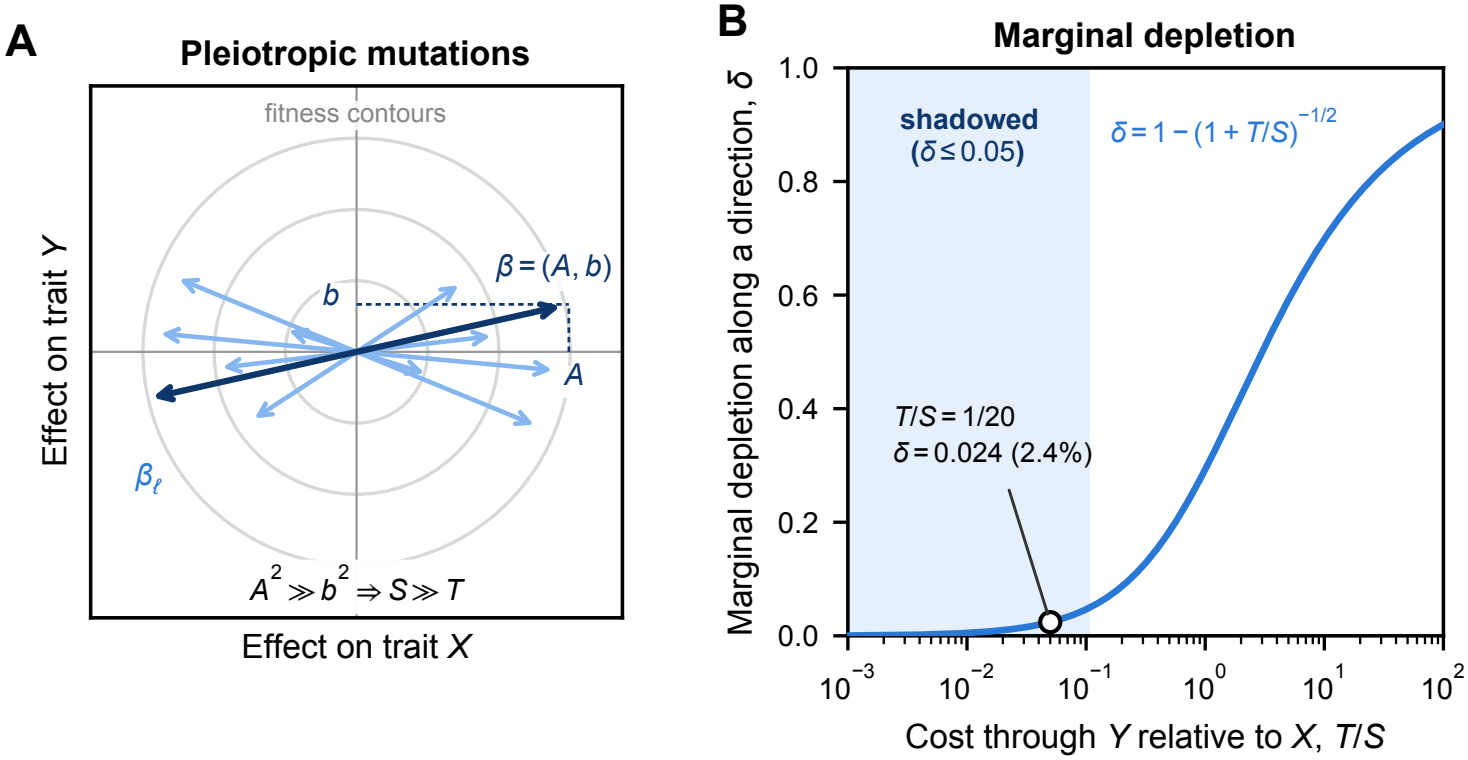
Pleiotropic shadowing in a two-trait Gaussian allelic model. **(A)** Each double-headed arrow represents the fixed pleiotropic direction *β*_*ℓ*_ at one locus. Mutations at that locus may vary in magnitude and act in either direction along the arrow. Light blue arrows illustrate variation in orientation and scale among loci, including both positive and negative slopes. The dark blue arrow highlights a focal direction *β* = (*A, b*)^*⊤*^, with effect scales *A* on *X* and b on *Y* (dashed lines). Grey circles are contours of equal selective cost for *q*_*X*_ = *q*_*Y*_ ; under equal selection, a direction with *A*^2^ ≫*b*^2^ incurs almost all of its cost through *X* (*S* = *q*_*X*_ *A*^2^ ≫ *T* = *q*_*Y*_ *b*^2^). **(B)** Marginal depletion *δ* = 1 − (1 + T/S)^*−*1*/*2^ (eq. 4)—the fraction of the *Y* -variance contributed by a direction that is removed when direct selection on *Y* is added to selection on X—plotted against the cost ratio T/S = q_*Y*_ b^2^/(*q*_*X*_ *A*^2^). Direct selection on *Y* is shadowed (*δ ≤* 0.05, shaded; T/S ≲ 0.1) when most of the selective cost arises through *X*. Open circle: *A*^2^/*b*^2^ = 20 with *q*_*X*_ = *q*_*Y*_, giving *T*/*S* = 1/20 and *δ* = 0.024. Across multiple directions, trait-level depletion is the weighted average of *δ*_*ℓ*_, with weights given by each direction’s contribution to *Y* -variance under selection on *X* alone (Appendix A).

Equation (4) captures *pleiotropic shadowing* (Fig. 1B): selection acts as a filter that reduces the contribution of mutations to standing variance. Acting alone, selection on *Y* leaves variance proportional to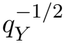, so increasing *q*_*Y*_ keeps lowering *Y* -variance. Yet when *S* ≫ T, selection on *X* already supplies almost all of the selective cost along this direction, leaving direct selection on *Y* nearly redundant alongside selection on *X* even though it would strongly reduce *Y* -variance in isolation (depletion relative to a finite neutral variance is quantified in Section 2).

#### Shadowing does not require covariance

Because (*A, b*)^*⊤*^ and (*A*,−*b*)^*⊤*^ incur the same costs *S* and *T*, adding direct selection on Y removes the same fraction *δ* of the *Y* -variance contributed by loci along either direction, and hence by any mixture of the two. When the two directions are equally represented (with matching mutation rates and effect scales), both the mutational and genetic covariances between *X* and *Y* cancel completely (*M*_*XY*_ = *G*_*XY*_ = 0), yet every mutation affecting *Y* still affects *X*, and direct selection on *Y* removes the exact same fraction *δ* of *Y* -variance—and is thus shadowed to the same extent (Appendix A).

### Unequal mutational inputs can drive shadowing under equal selection

Shadowing also does not require stronger direct stabilizing selection on *X*. Under identical selection curvatures (*q*_*X*_ = *q*_*Y*_ ), the cost ratio reduces to *T/S* = *b*^2^/*A*^2^ and is set entirely by mutational effect sizes. If squared mutational effects are 20-fold larger on *X* than on *Y* (*A*^2^/*b*^2^ = 20), adding equally strong direct selection on *Y* removes only 2.4% of the remaining *Y* -variance (Fig. 1B). More generally, the trait experiencing the greater selection-weighted squared mutational effect (larger *q*_*X*_*A*^2^) acts as the dominant selective filter. Applied across loci under comparable selection curvatures, selection on a trait that receives larger mutational effects, and hence greater mutational input, tends to shadow direct selection on traits that share its mutations.

Because freely recombining loci contribute additively to G, the same logic extends to many loci with different pleiotropic directions *β*_*ℓ*_ (Fig. 1A; Appendix A), with trait-level depletion given by a variance-weighted average of the directional *δ*_*ℓ*_. This construction is an idealized form of *consistent pleiotropic coupling* : mutational effects on different traits are proportional within each locus, although their ratios may differ among loci (Wagner, 1989). Real mutations need not exhibit such consistent coupling: their relative effects across traits can vary from one mutation to the next, and their pleiotropic costs can be distributed across several selected traits. We therefore ask next whether shadowing persists under these conditions.

## 2. Pleiotropic shadowing under heterogeneous mutational effects

We next move from the Gaussian allelic approximation to mutation–selection–drift balance among rare alleles. In this framework, each new mutation can have its own combination of effects across traits, allowing us to examine independently varying trait effects and costs distributed across several selected traits. Consider a *K*-dimensional additive phenotype with genotypic value vector *z* ∈ ℝ ^*K*^ under Gaussian stabilizing selection around an optimum at *z* = 0 (with any Gaussian environmental covariance absorbed into *Q*; Methods),

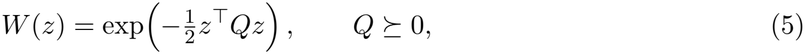

where *Q* is the positive-semidefinite stabilizing-selection curvature matrix (hereafter the curvature matrix); Section 1 is the case *K* = 2 with *Q* = diag(*q*_*X*_, *q*_*Y*_ ). In our baseline model, *Q* has full rank (rank(*Q*) = *K*), so that every trait directly affects fitness. Let *G*(*Q*) denote the equilibrium additive genetic covariance matrix maintained under *Q*, with *G*_*jj*_ the genetic variance of trait *j*. For diagonal *Q* = diag(*q*_1_,. .., *q*_*K*_), we write 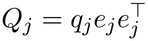 for the component of selection along the unit coordinate vector *e*_*j*_.

As in Section 1, we quantify the marginal contribution of direct selection on a focal trait *Y* as the fraction *Δ*_*Y*_ of Y -variance removed by adding *Q*_*Y*_ once selection on all other traits (*Q* − *Q*_*Y*_ ) is already in place; for comparison, we also define the depletion 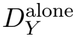 caused by direct selection on *Y* acting alone relative to neutrality:

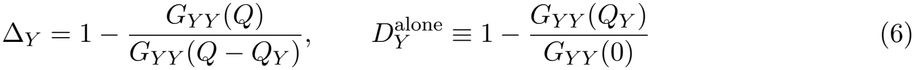

(for trait *j* we write Δ_*j*_ and 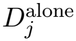). Direct selection on *Y* is pleiotropically shadowed when 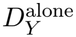 is large but Δ_*Y*_ is small, that is, when selection on *Y* strongly depletes *Y* -variance on its own but contributes little additional depletion once selection on the rest of the phenotype is already present. We now ask what determines when these two quantities diverge.

### Standing variance reflects mutation persistence under total fitness cost

A mutation’s contribution to standing variance in *Y* depends on its squared effect on *Y* and its allele-frequency trajectory, which is governed by its total fitness cost across all traits together with genetic drift. Consider a randomly mating diploid population of effective size *N*_*e*_ centered at the optimum, where new mutations arise at distinct sites at haploid genomic rate *U*, with additive effect vectors *a* ∈ ℝ^*K*^ drawn from a zero-mean distribution *F* with per-mutation covariance *Σ*_*m*_ = E_*F*_ [aa^*⊤*^]. A rare mutation of effect a displaces heterozygotes from the optimum, incurring a heterozygous fitness cost of approximately 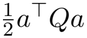, and its allele-frequency dynamics under selection and drift are governed by the population-scaled total cost 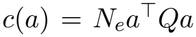(Robertson, 1956; Simons et al., 2018); for diagonal *Q*, this is the sum Σ_*k*_ *c*_*k*_(*a*) of the costs 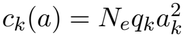 incurred through each trait. In the rare-allele regime, where segregating sites contribute additively and approximately independently (Appendix B), summing expected contributions over the mutational input gives

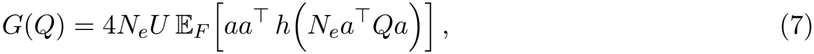

where *h*(*c*) is a mutation’s expected cumulative contribution to heterozygosity before loss or fixation, relative to that of a neutral allele (*h*(0) = 1), so that 2*N*_*e*_*h*(*c*) is its persistence time in generations (Houle et al., 1996). Selection on other traits thus reduces genetic variance in *Y* by shortening the persistence of the very mutations that generate variation in *Y* .

### Marginal selection acts only on mutations surviving pleiotropic filtering

For a focal trait *Y* under diagonal *Q*, split each mutation’s scaled cost into a direct component 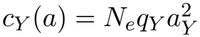 and a pleiotropic component *c*_*−Y*_ (*a*) = Σ_*k≠Y*_ *c*_*k*_(*a*), the counterparts of *T* and *S* in Section 1. Equation (7) then gives

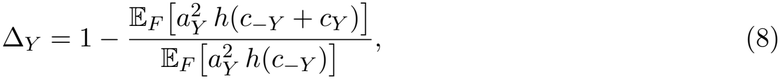

whereas, written in terms of *h*, the variance depletion under direct selection alone (eq. (6)) is 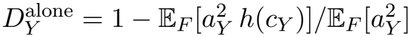 (Appendix C.1). The two expressions average each mutation’s fractional reduction in persistence over the same mutational distribution, but with different baseline costs and weights: selection on *Y* alone weights each mutation by its squared effect 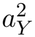, whereas Δ_*Y*_ weights it by 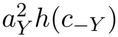, that is, only insofar as it survives the pleiotropic filter already imposed by the other traits. Direct selection on *Y* is therefore shadowed when adding c_*Y*_ barely reduces the persistence of these surviving mutations relative to h(c_−*Y*_), even though it strongly reduces persistence when acting alone. Equation (8) is the rare-allele counterpart of eq. (4), with the persistence ratio *h*(*c*_−*Y*_ + *c*_*Y*_)/*h*(*c*_−*Y*_) replacing [*S*/(*S* + *T* )]^1*/*2^.

### House-of-cards balance yields a simple shadowing criterion

To obtain closed-form results, we use the stochastic house-of-cards (SHC) approximation, *h*_SHC_(*c*) = 1/(1 + *c*) (Bürger et al., 1989; Chantepie and Chevin, 2020), giving *G*(*Q*) = 4*N*_*e*_*U* E_*F*_[*aa*^⊤^/(1 + *N*_*e*_*a*^⊤^*Qa*)], which interpolates between the neutral limit 4*N*_*e*_*U* Σ_*m*_ when drift dominates and the deterministic house-of-cards regime of Turelli (1984), *G* = 4*U* E_*F*_[*aa*^⊤^/(*a*^⊤^*Qa*)], when selection dominates. Under this approximation, shadowing reduces to a comparison of a mutation’s pleiotropic and direct costs, and eq. (8) becomes

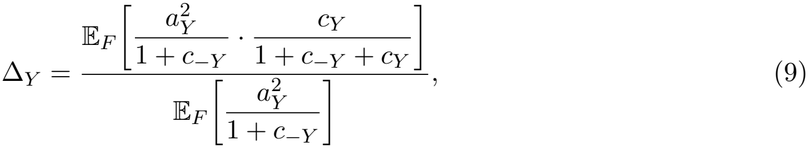

the average of *c*_*Y*_ /(1 + c_*− Y*_ + *c*_*Y*_ ) over mutations, weighted by their contribution to *Y* -variance in the absence of direct selection on *Y* . Direct selection on *Y* is thus shadowed whenever the mutations contributing to standing variance in *Y* already incur large pleiotropic costs, *c*_*−Y*_ *≫c*_*Y*_, even if *c*_*Y*_*≫* 1 so that direct selection alone would deplete *Y* -variance strongly. Because c_*−Y*_ is summed over all other traits, this criterion can be met without any single dominant trait: many traits with moderate costs suffice.

### Shadowing arises without consistent coupling in a twelve-trait model

To test the shadowing criterion of eq. (9) without consistent coupling or a single dominant trait, we examined a model with independent mutational effects across traits. Twelve traits experience equal curvature (*Q* = *qI*, where I is the *K* × *K* identity matrix), and each new mutation has independently drawn effects 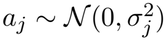 on each trait (here normality describes new mutations, not segregating allelic effects at a locus), so there is zero mutational and equilibrium genetic covariance and no consistent coupling; mutations vary continuously in magnitude and in their relative effects across traits, and therefore in both their total selective cost and the balance between direct and pleiotropic costs. The only systematic asymmetry among traits is their mutational input: four traits receive larger input than the other eight (mean scaled costs .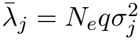 of 100 and 5, respectively). The mean pleiotropic cost of a mutation is the sum of its mean costs through the other eleven traits. For a small-input trait this is 435 (= 4 × 100 + 7 × 5), 87 times its mean direct cost of 5; for a large-input trait it is 340 (= 3 × 100 + 8 × 5), only 3.4 times its direct cost of 100. Under SHC, direct selection on a small-input trait removes 88.1% of its neutral variance when acting alone but only 7.9% when added to selection on the other eleven traits, whereas for a large-input trait the corresponding values are 99.1% and 57.1% (Fig. 2A). The exact diffusion formula *h*_D_(*c*) for effective underdominant allele-frequency dynamics (Robertson, 1956; Simons et al., 2018; Appendix G) gives nearly identical predictions except for a slightly smaller acting-alone depletion on a small-input trait (83.4%; Fig. S1A).

**Figure 2:**
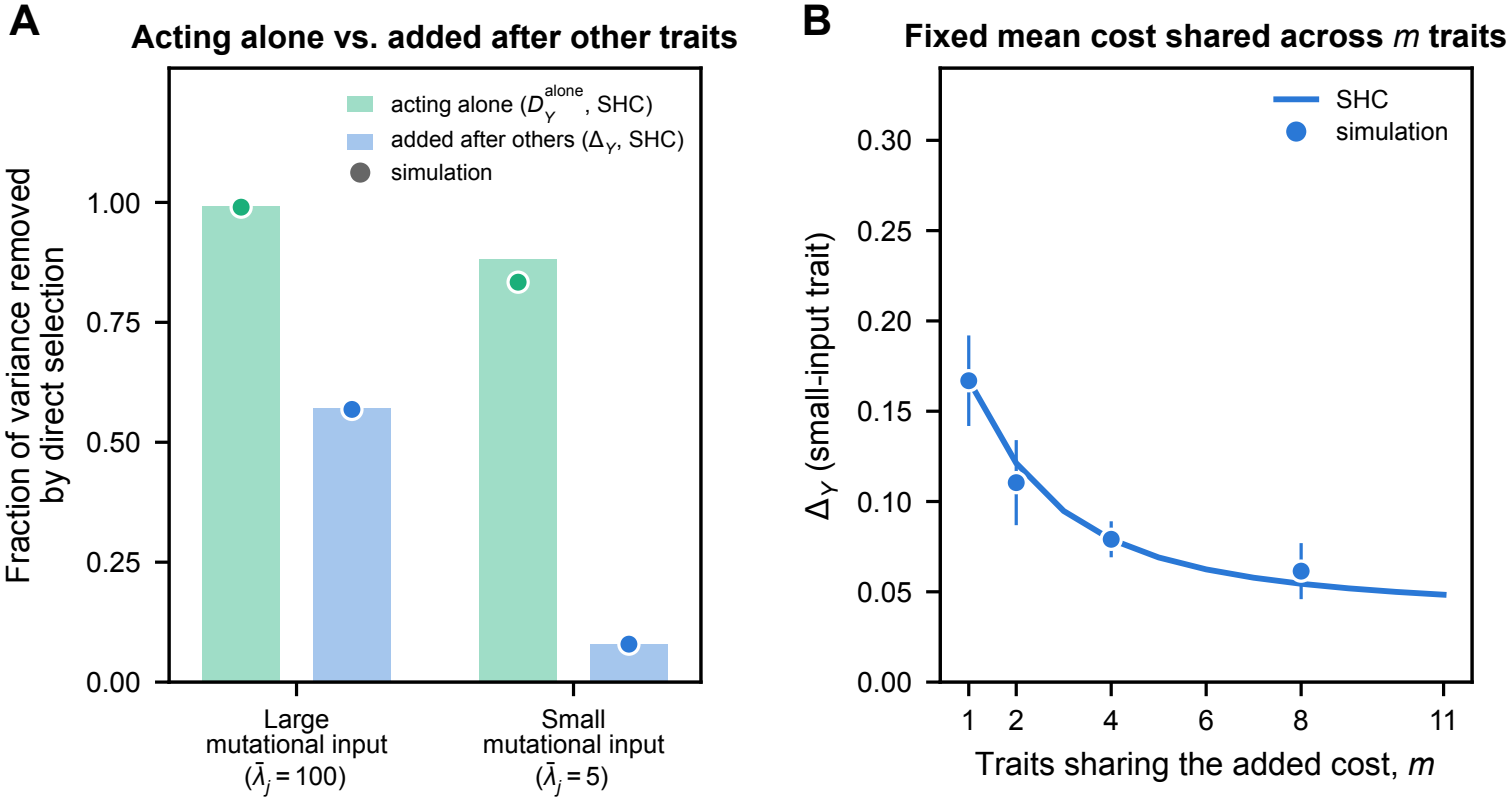
Pleiotropic shadowing with heterogeneous mutational effects. Twelve traits under equal stabilizing-selection curvature (*Q* = *qI*), with the effects of each new mutation drawn independently from 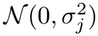, so that traits differ only in mean scaled mutational cost 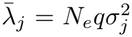. **(A)** Fraction of variance removed by direct selection for traits with large (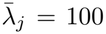 four traits) and small (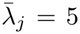 eight traits) mutational input. The two bars use different baselines: selection acting alone is compared with neutral variance, 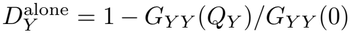 (eq. 6; green), whereas selection added after the other eleven traits is compared with the variance maintained without it, Δ_*Y*_ = 1 - *G*_*YY*_ (*Q*)/G_*YY*_ (*Q* − *Q*_*Y*_ ) (blue). Bars show SHC predictions (eqs. 7 and 9). **(B)** Δ_*Y*_ for a small-input trait when the same mean pleiotropic cost E[c_*−Y*_ ] is shared across different numbers of traits: each non-focal trait has baseline mean cost 5, and an additional mean cost of 380 is divided equally among *m* of them (*m* = 4 is the model of panel A). Curve shows the SHC prediction. In both panels, points show individual-based simulations (*N* = 10^4^, *U* = 0.002; error bars, *±*2SE across replicate populations); predictions from the exact diffusion formula *h*_D_ are nearly identical and account for the slight SHC–simulation discrepancy in the small-input, acting-alone case (Fig. S1).

Individual-based multilocus simulations with free recombination (*N* = 10^4^ diploids, *U* = 0.002; see Methods), which allow linkage disequilibrium and other departures from independence among segregating loci, agreed closely with these predictions (matching *h*_D_ in the small-input acting-alone case). Direct selection on a small-input trait removed 83.4% (*±*0.4% SE) of neutral variance when acting alone but only 7.9% (*±*0.5%) at the margin, compared with 99.0% (*±*0.0%) and 56.8% (*±*0.2%) for a large-input trait (Fig. 2A).

Shadowing is also graded rather than all-or-none, and does not require a distinct group of high-input traits. When all twelve traits are equivalent, direct selection on any one removes only about a quarter of the variance remaining under selection on the other eleven, compared with a reduction of more than 80% when it acts alone. Shadowing is thus already present without heterogeneity in mutational input, and the marginal contribution of direct selection declines steadily as a subset of other traits receives progressively larger mutational input (Fig. S1B).

### Distributed filtering strengthens shadowing

The twelve-trait example distributes most pleiotropic cost across four high-input traits. We next asked whether shadowing depends only on the mean pleiotropic cost or also on how that cost is distributed across traits. To isolate this effect, we held the mutational variance and selection strength of the focal trait, the number of traits, and the mean total pleiotropic cost fixed while varying how many traits shared the additional cost. Each of the eleven non-focal traits has a baseline mean cost of 5, and an additional mean cost of 380 is divided equally among m of them (m = 4 is the model above).

Concentrating this cost in one trait leaves many mutations affecting *Y* weakly filtered, because their effect on that trait happens to be small. Distributing the same cost across several traits makes such escape increasingly unlikely, because keeping a mutation’s total pleiotropic cost small now requires small effects along several filtering directions simultaneously. With normally distributed effects, the pleiotropic cost c_*−Y*_ of a mutation has mean 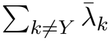 and variance 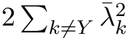, so distributing a fixed mean pleiotropic cost among more traits reduces the variance in total pleiotropic cost among mutations.

Accordingly, the SHC prediction for Δ_*Y*_ falls more than threefold, from 16.7% at *m* = 1 to 12.1% at m = 2, 5.4% at m = 8, and 4.8% at m = 11, while 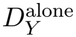 remains unchanged (Fig. 2B; predictions from *h*_D_ are nearly identical, Fig. S1C). Individual-based simulations closely reproduce this decline, yielding 16.7% (*±*1.3%), 11.0% (*±*1.2%), and 6.1% (*±*0.8%) at m = 1, 2, and 8, respectively.

The same decline occurs when mutational effects follow independent Laplace (double-exponential) rather than normal distributions of equal variance, although Δ_*Y*_ roughly doubles because Laplace distributions place more probability mass both near zero (allowing more mutations to escape pleiotropic filtering) and in the tails (giving rare large-*a*_*Y*_ mutations greater weight); Δ_*Y*_ nevertheless remains far below 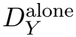 (Appendix C.3; Fig. S1C).

## 3. Effective dimensionality as phenotypic complexity increases

Shadowing of individual traits does not by itself imply that stabilizing selection is low-dimensional.

In the twelve-trait model of Section 2, each of the eight small-input traits has a marginal depletion of only Δ_*Y*_ = 7.9% under SHC, yet removing selection on all eight together inflates their variances by 45% under SHC and 50% under the exact diffusion formula (52% *±* 4% SE in simulations; Appendix D.2; Fig. S2). Relaxing selection on one trait at a time therefore does not reveal how many dimensions of selection are required to constrain genetic variation across the phenotype as a whole.

To measure that, consider relaxing selection from *Q* to a positive-semidefinite matrix *Q*_*S*_ with 0 ⪯ *Q*_*S*_ ⪯ *Q*, while holding mutation and population size fixed. Here *B*_1_ ⪯ *B*_2_ means *u*^⊤^*B*_1_*u* ≤ *u*^⊤^*B*_2_*u* for every phenotypic direction *u* ∈ ℝ ^*K*^, so selection is never strengthened along any direction and no mutation incurs a greater selective cost. We define the *effective dimensionality of stabilizing selection* as the smallest rank of a reduced curvature matrix that keeps genetic variance within a factor 1 + *ε* of G(Q) along every phenotypic direction:

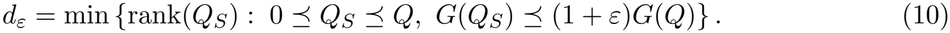

We use *ε* = 0.1 (a 10% tolerance on variance inflation) for numerical examples unless otherwise stated; our qualitative scaling results hold for any *ε* > 0. Because both *Q*_*S*_ and the constraint on *G* are defined over all phenotypic directions rather than over measured trait coordinates, *d*_*ε*_ is invariant to linear reparameterizations of the traits (Appendix D.2; Fig. S2). It counts the selection axes required to preserve standing variation, which can be far fewer than the *K* = rank(*Q*) fitness-relevant traits.

### Effective dimensionality under Gaussian mutational effects

When mutational effects are multivariate normal with arbitrary mutational covariance Σ_*m*_ and selection matrix *Q*, the optimal rank-*r* relaxation retains selection along the *r* axes carrying the largest mean mutational fitness costs, whose scaled values 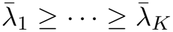 are the eigenvalues of *N*_*e*_*Q*Σ_*m*_ (simply 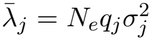 for mutationally independent traits under diagonal *Q*; Appendix D.1).

Writing a mutation’s standardized effect along axis *k* (in the coordinates in which *N*_*e*_*Q*Σ_*m*_ is diagonal) as an independent standard normal *X*_*k*_, full selection imposes total scaled cost 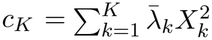 and leaves standing variance along axis *j* proportional to 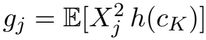. Retaining selection only along the leading *r* axes reduces the cost to 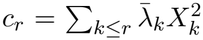. For any axis *j* > *r* on which selection is relaxed, *X*_*j*_ is independent of *c*_*r*_, so its variance becomes proportional to 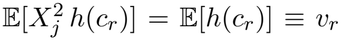, increasing by a factor *v*_*r*_/*g*_*j*_. Because the proportional increase in variance is at least as large along a relaxed axis as along a retained axis (Appendix D.1), and axis *r* + 1 has the smallest *g*_*j*_ among the relaxed axes, the largest variance-inflation factor is *v*_*r*_/*g*_*r*+1_, giving

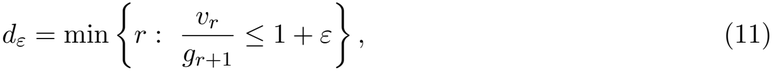

with *d*_*ε*_ = *K* if no *r* < *K* satisfies the inequality. In the twelve-trait model of Section 2, relaxing selection on even two of the eight small-input traits exceeds the 10% tolerance, so eq. (11) requires retaining selection on eleven of the twelve axes (*d*_0.1_ = 11; Appendix D.2; Fig. S2). This small model is therefore almost full-dimensional: each shadowed trait is individually dispensable, but the eight are not collectively so. Whether selection dimensionality can fall well below trait number thus depends on how mutational input is structured across traits and how d_*ε*_ scales as trait number *K* grows.

What happens to *d*_*ε*_ as phenotypic complexity increases? Under equal stabilizing selection across traits (*Q* = *qI*), each trait’s mean scaled cost is proportional to its per-generation mutational variance ( 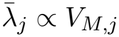, where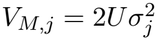). Evaluating *d*_0.1_ from eq. (11) under SHC, we compare two ways in which added traits can arise: as mutationally independent traits, or through shared developmental parameters.

### High-*V*_*M*_ traits dominate selective filtering

Suppose first that traits are mutationally independent and differ in mutational variance *V*_*M,j*_. To ensure that no trait is nearly neutral on its own, we start with a baseline-plus-lognormal (“floor”) model in which each trait has a baseline mutational variance 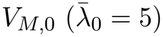 plus a lognormal excess, 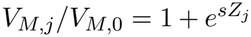 with *Z*_*j*_ ∼ *N* (0, 1) 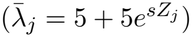, where the dispersion parameter s controls the spread of the excess and every trait has 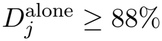.

Even though all traits share the same curvature *q*, selective filtering concentrates on the high-*V*_*M*_ tail (Fig. 3A). In a 50-trait realization at *s* = 2.5, the 15 traits with the largest *V*_*M*_ account for 97% of total mutational variance and correspond to the *d*_0.1_ = 15 retained selection axes; direct selection on the highest-*V*_*M*_ traits still removes a large fraction of the variance remaining under selection on the other traits (Δ_*j*_ up to 77%). The remaining 35 lower-*V*_*M*_ traits have Δ_*j*_ ≤ 2.1% and are collectively shadowed (70% of the traits).

**Figure 3:**
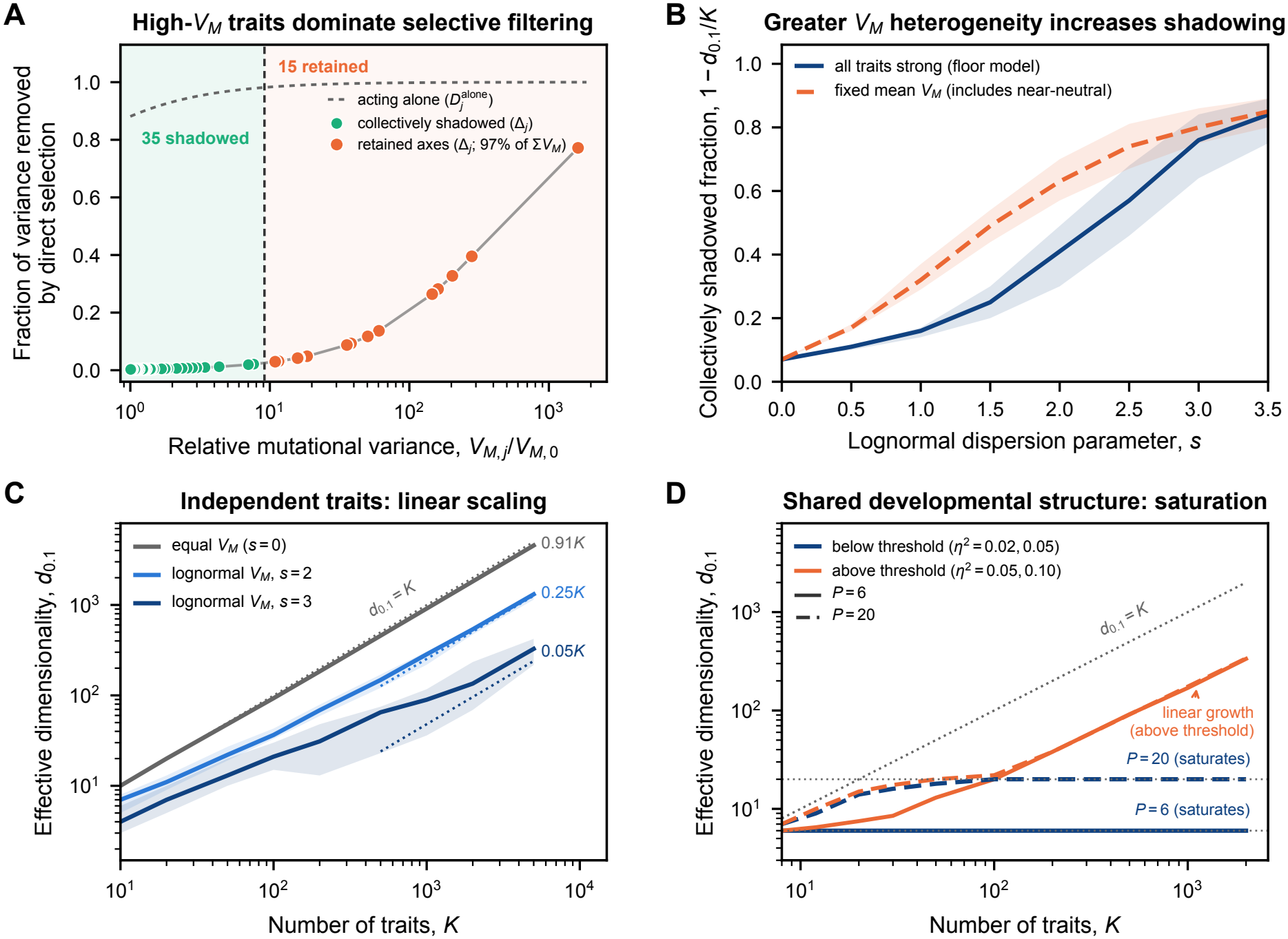
Mutational architecture and the scaling of effective selection dimensionality. Equal stabilizing-selection curvature across traits (*Q* = *qI*, normally distributed mutational effects, SHC; baseline mutational variance *V*_*M*_,_0_ corresponds to 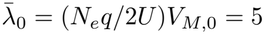. **(A)** One 50-trait floor-model realization 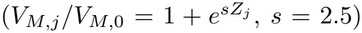, in which every trait’s genetic variance is strongly reduced under direct selection alone (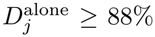, grey dashed curve). At the margin (Δ_*j*_, circles), the vertical dashed line separates the 15 highest-*V*_*M*_ retained axes (orange, accounting for 97% of ∑_*j*_ *V*_*M*_,_*j*_, *d*_0_._1_ = 15) from the 35 collectively shadowed lower-*V*_*M*_ traits (green, Δ_*j*_ ≤ 2.1%). **(B)** Collectively shadowed fraction 1 − *d*_0_._1_/*K* at *K* = 100 against the dispersion parameter *s* of the 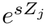 term, for the floor model (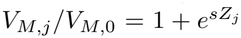, solid blue) and the fixed-mean lognormal (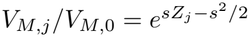, dashed orange); *s* equals SD(log *V*_*M*_) for the fixed-mean lognormal, whereas adding the positive lower bound compresses variation on the logarithmic scale so that realized SD(log *V*_*M*_) ≈ 0.5–0.6 *s*. Curves and shading, median and 10–90% range across 100 independently sampled sets of mutational variances. **(C)** Effective dimensionality *d*_0_._1_ against trait number *K* for mutationally independent traits with equal (*s* = 0) and fixed-mean lognormal (*s* = 2, 3) mutational variances (median and range of 10 random sequences; colored dotted segments and right-margin labels show asymptotic scaling 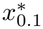 *K* of eq. 12; grey dotted line, *d*_*ε*_ = *K*). **(D)** Traits that are random linear combinations of *P* shared developmental parameters plus one trait-specific parameter each (Σ_*m*_ ∝ ΨΨ^⊤^ + *η*^2^*I*), for *P* = 6 (solid) and *P* = 20 (dashed); grey dotted line, *d*_*ε*_ = *K*. When the ratio *η*^2^ of trait-specific to shared mutational variance is below the threshold in eq. (13) (*η*^2^ = 0.02 for *P* = 6 and 0.05 for *P* = 20, blue), *d*_0_._1_ saturates at *P* (horizontal dotted lines). For the larger ratios shown (*η*^2^ = 0.05 for *P* = 6 and 0.10 for *P* = 20, orange; the two orange curves nearly coincide for *K* ≥ 200), *d*_0_._1_ grows linearly with *K*.

As *s* increases, the collectively shadowed fraction 1 - *d*_0.1_/*K* rises rapidly: at *K* = 100 under the floor model, the median shadowed fraction increases from 7% at *s* = 0 to 41% at *s* = 2 and 76% at *s* = 3 (Fig. 3B). Increasing *s* in the floor model also raises mean mutational input 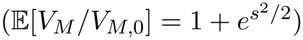 rather than merely redistributing a fixed mutational budget, so we also evaluated a pure lognormal with fixed mean 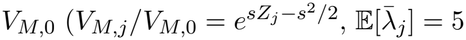, where *s* equals the standard deviation of log *V*_*M*_ ). The fraction of omitted axes (1 - *d*_0.1_/*K*) rises even faster there (63% at *s* = 2 and 80% at *s* = 3; Fig. 3B), but part of this rise reflects traits that receive so little mutational input that direct selection on them alone would have little effect. Such traits are weakly selected rather than shadowed, so we take the floor model, in which every trait has a substantial 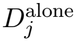, as the cleaner measure of shadowing.

### Heterogeneity reduces the fraction of required selection axes without bounding *d*_*ε*_

Although heterogeneity in *V*_*M*_ shadows a large fraction of the traits at any given *K*, adding further independent traits drawn from any *V*_*M*_ distribution with a finite mean still makes *d*_*ε*_ grow linearly with trait number (Fig. 3C):

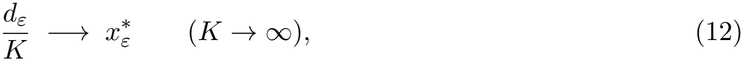

where 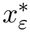 is the smallest fraction of the highest-*V*_*M*_ traits that together account for 1/(1 + *ε*) of the total mutational variance (Appendix D.3). Intuitively, at large *K* the costs *c*_*K*_ and *c*_*r*_ concentrate around their means across mutations; under SHC (h(c) ≈ 1/c), the largest inflation factor *v*_*r*_/*g*_*r*+1_ (eq. (11)) then approaches E[*c*_*K*_]/E[*c*_*r*_], the inverse of the retained fraction of total mutational variance. Keeping inflation within 1 + *ε* therefore requires retaining a fraction 1/(1 + *ε*) of total mutational variance, which takes a fixed fraction 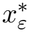 of traits, so doubling *K* roughly doubles the number of traits required.

Under the fixed-mean lognormal model—shown in Fig. 3C to hold mean mutational cost constant while parameterizing directly by *s* = SD(log *V*_*M*_ )—increasing *s* reduces the limiting fraction 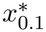 nearly twentyfold, from 0.91 for equal *V*_*M*_ (*s* = 0) to 0.25 at *s* = 2 and 0.05 at *s* = 3 (*d*_0.1_/*K* = 0.26 and 0.07 at *K* = 5,000). Importantly, this steep drop is not an artifact of weakly selected traits: under the floor model (where every trait has 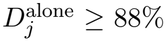), 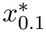 likewise falls from 0.91 to 0.46 at *s* = 2 and 0.05 at *s* = 3 (*d*_0.1_/*K* = 0.47 and 0.07 at *K* = 5,000). Such linear scaling with reduced slopes also holds for exponential *V*_*M*_, architectures that include neutral traits, and models in which total mean mutational cost is held fixed as *K* grows to keep per-mutation selection weak (Appendices D.3, D.5; Fig. S3B).

Under independent sampling, *d*_*ε*_ avoids this linear growth only when the *V*_*M*_ distribution has an infinite mean—such as a heavy power-law tail Pr(*V*_*M*_ > *x*) ∝ *x*^*− α*^ with *α* < 1—so that a handful of extreme traits continue to dominate total mutational variance as *K* grows (Appendix D.3; Fig. S3A).

### Shared developmental structure allows d_*ε*_ to saturate

Additional traits can instead depend on a shared set of developmental or physiological parameters (Slatkin, 1987; Wagner, 1989) while retaining trait-specific mutational variation. Suppose each trait is a random linear combination of *P* shared parameters plus one trait-specific parameter, with independent Gaussian mutational perturbations to both. The mutational covariance is then Σ_*m*_ ∝ ΨΨ^*⊤*^ + *η*^2^I (see McGuigan et al., 2014b), where Ψ maps shared parameters to traits (scaled to unit average shared variance per trait) and *η*^2^ measures trait-specific mutational variance relative to the shared component (Appendix D.4). For *η*^2^ > 0, Σ_*m*_ remains full rank and every trait retains unique mutational variation, so this is not simply a redundant reparameterization of *P* latent traits.

In this model, *d*_*ε*_ can remain bounded as *K* increases when the shared component is sufficiently strong. For fixed *P* > 4, a sufficient condition is

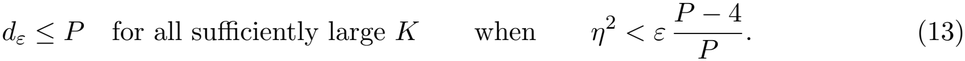

The factor (*P* - 4)/*P* reflects variation in the shared cost among mutations: for large *P* it approaches 1, so saturation requires only *η*^2^ < *ε*, whereas at small *P* more mutations happen to have small shared cost and escape filtering. This bound is derived in Appendix D.4; the exact condition is slightly less restrictive and also permits saturation for some smaller *P* . For *ε* = 0.1 the sufficient threshold is *η*^2^ < 0.033 at *P* = 6 and *η*^2^ < 0.080 at *P* = 20. Accordingly, in Fig. 3D, *d*_0.1_ saturates at *P* = 6 for *η*^2^ = 0.02 and at *P* = 20 for *η*^2^ = 0.05, whereas the larger ratios *η*^2^ = 0.05 (*P* = 6) and *η*^2^ = 0.10 (*P* = 20), which also exceed the exact saturation thresholds (Appendix D.4), produce linear growth. Saturation occurs because each added trait introduces both shared and trait-specific selective cost; both sums grow in proportion to *K*, so their ratio approaches a constant, and when trait-specific input is small enough, selection on the *P* shared directions remains sufficient at arbitrarily large *K*. Thus, unlike finite-mean architectures with mutationally independent traits, shared developmental structure can keep the number of selection axes required to constrain *G* bounded even while both Σ_*m*_ and *Q* remain full rank. This saturation persists when total mean mutational cost is held fixed as *K* grows (Appendix D.5; Fig. S3C).

## 4. Persistence spectra report how selective filtering is distributed

To connect the effective dimensionality of stabilizing selection to empirical data, we compare two measurable covariance matrices: the standing genetic covariance *G*, which reflects mutational input filtered by selection and drift, and the mutational covariance *M*, which captures newly generated variation prior to substantial selective filtering (Cai et al., 2025). Generalizing the classical single-trait ratio *V*_*G*_/*V*_*M*_ to arbitrary linear combinations of traits yields a coordinate-invariant *persistence spectrum*—an empirical window onto how selective filtering is distributed across phenotypic space— whose low-persistence modes bound *d*_*ε*_ from below under a Gaussian benchmark. Below, we define this spectrum, apply it to the *Drosophila* wing, and show how mutational architecture governs the mapping from realized filtering to underlying selection.

### From *V*_*G*_/*V*_*M*_ to a multivariate persistence spectrum

For a single trait *j*, the ratio of standing genetic variance *V*_*G*_ to mutational variance *V*_*M*_ equals 2*N*_*e*_ at neutral mutation–drift balance, and under mutation–selection–drift balance it approximates the persistence time (in generations) of mutations affecting the trait (Houle et al., 1996). With *M* = 2*U* Σ_*m*_, eq. (7) gives, without any assumption on the shape of the mutational effect distribution *F*,

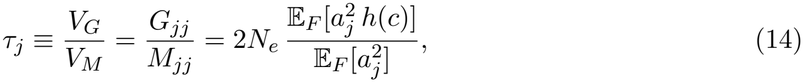

where *c* = *N*_*e*_*a*^*⊤*^*Qa* is a mutation’s total scaled cost across the phenotype. Trait-level *V*_*G*_/*V*_*M*_ therefore reflects filtering by total selection across all traits a mutation affects (Appendix E.1).

To extend this ratio to a multivariate phenotype, we evaluate *v*^*⊤*^*Gv*/*v*^*⊤*^*Mv* for linear trait combinations *v*^*⊤*^*z*. Starting with the combination that has the smallest ratio, we find the next smallest among combinations mutationally uncorrelated with it 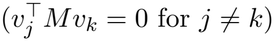, and so on. These combinations satisfy the generalized eigenproblem

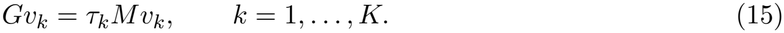

We call the eigenvalues *τ*_*k*_ (equivalently, the eigenvalues of *M*^−1/2^*GM*^−1/2^) *persistence eigenvalues*, and each trait combination *v*_*k*_ together with its eigenvalue *τ*_*k*_ a *persistence mode*. A small *τ*_*k*_ indicates strong realized filtering along trait combination *v*_*k*_. Under the Gaussian mutational benchmark of Section 3, these modes coincide with the axes that determine *d*_*ε*_ in eq. (11), with the shortest persistence corresponding to the largest mean cost 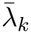. Because relaxing selection on any mode whose *τ*_*k*_ lies more than a factor 1 + *ε* below the plateau of weakly or indirectly filtered directions necessarily inflates its variance beyond the tolerance, the number of such low-persistence modes provides a scale-free lower bound on *d*_*ε*_; moreover, when *N*_*e*_ is known, (*G, M*) uniquely determines the underlying cost spectrum (Appendices E.2–E.3; Fig. S4). In particular, under Gaussian mutational effects, selection on a single trait combination lowers persistence along that mode alone and leaves all *M*-orthogonal directions on a flat plateau of higher persistence. This flat plateau is the benchmark prediction we test against the wing below.

### The *Drosophila* wing reveals heterogeneous filtering across shape space

We computed this persistence spectrum from the outbred *G* and homozygous *M* matrices of Houle et al. (2017) for *Drosophila melanogaster* wing size and 24 Procrustes shape variables, using homozygous *M* because it resolves more mutational dimensions. Because *M* was estimated in homozygous lines while *G* comes from an outbred population, we report empirical *τ*_*k*_ on the published homozygous-*M* scale and focus on relative persistence ratios, which are unchanged if homozygous *M* approximates additive mutational covariance up to a common scalar factor (Appendix E.5, where heterozygous *M* recovers the same qualitative pattern). Wing size is a natural candidate for a dominant filter: univariate shape persistence is 2.4–10.2 times that of size (median 4.8), and size accounts for 84% of tr *M* on the dimensionless log-size and Procrustes scale of Houle et al. (2017). Under the Gaussian benchmark, size-only filtering predicts a size-associated low-persistence mode followed by a flat residual plateau.

Instead, across the *k* = 12 well-resolved leading axes of *M* (omitting rank-deficient or noisy trailing dimensions; Table S1 and Fig. S5B for *k* = 6–18 leading axes), empirical persistence eigenvalues *τ*_*k*_ form a broad, graded spectrum (Fig. 4). Wing size loads primarily on the shortest-persistence modes, with modes 1 and 2 accounting for 95% of its mutational variance and modes 3–12 for only 5% (Fig. 4; Fig. S5C). Yet across these remaining, nearly pure wing-shape modes (3–12), persistence still spans a 12-fold range, exceeding the spread under the flat-spectrum Wishart null models we examined (Appendix E.5; Fig. S5A). Realized filtering in the *Drosophila* wing therefore appears heterogeneous across wing shape, although a formal rejection of a flat spectrum would require uncertainty estimates calibrated to the original covariance analyses.

**Figure 4:**
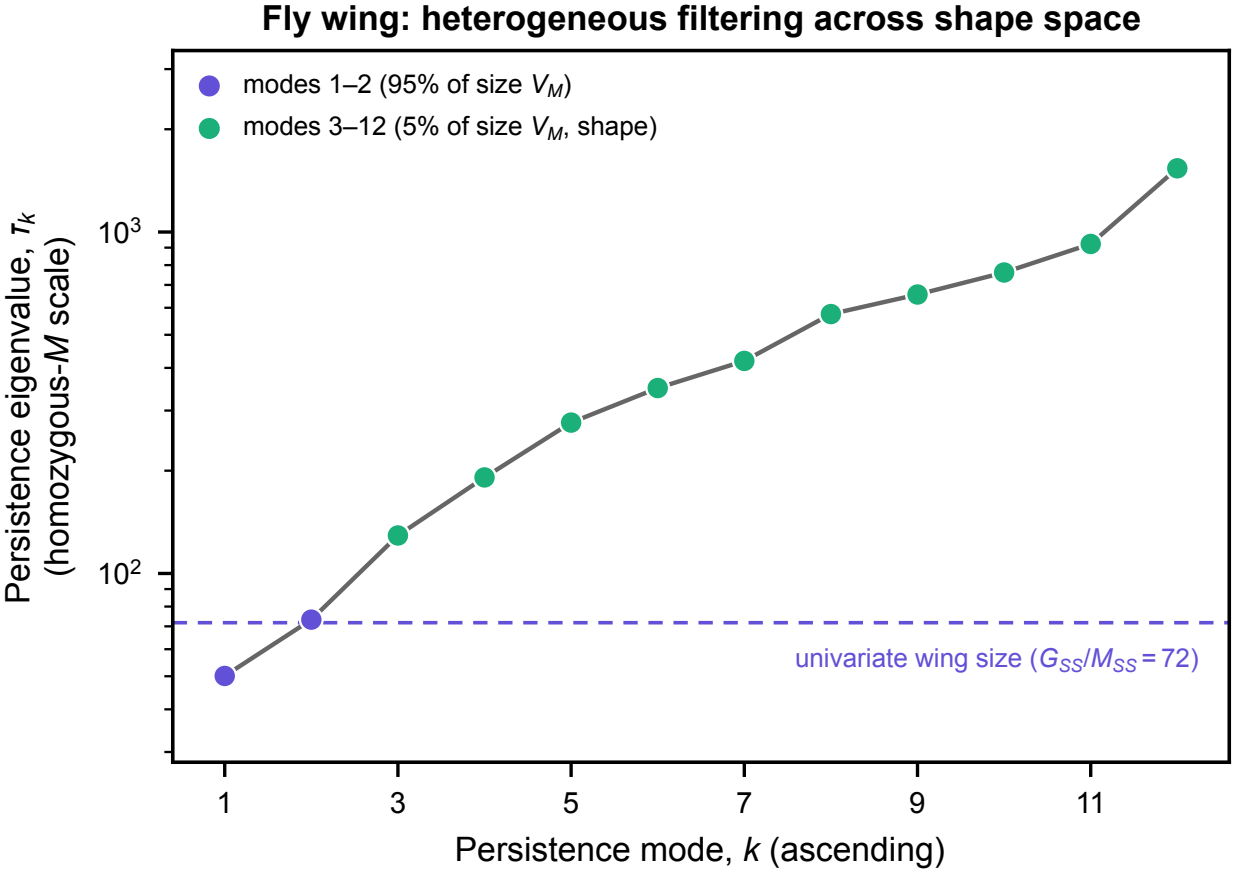
Persistence spectrum of the *Drosophila* wing. Empirical persistence eigenvalues *τ*_*k*_ (eq. 15) across the twelve leading axes of homozygous *M* for *Drosophila melanogaster* wing size and shape. Violet, modes 1–2 (accounting for 95% of wing-size *V*_*M*_); teal, modes 3–12 (accounting for 5% of wing-size *V*_*M*_ yet spanning a 12-fold range without a flat plateau); dashed violet line, univariate wing-size ratio (*G*_*SS*_/*M*_*SS*_ = 72). Empirical values are reported on the published homozygous-*M* scale; their interpretation as absolute persistence times depends on conversion to additive mutational covariance (Appendix E.5). Gaussian-benchmark persistence spectra are shown in Fig. S4C, sampling calibration, axis-count sensitivity, and mode-by-mode size loading in Fig. S5, and non-Gaussian magnitude-coupling analyses in Fig. S6.

### From persistence spectra to underlying selection

A broad, graded persistence spectrum demonstrates heterogeneous realized filtering, but it does not by itself identify which traits are directly selected or how many axes are under selection. First, even under Gaussian mutational effects, low persistence along a measured direction need not reflect direct selection on it: selection on unmeasured traits that covary mutationally with measured directions lowers persistence along those directions through pleiotropy (Appendix E.3). Second, outside the Gaussian benchmark, effect magnitudes can be coupled across directions that are uncorrelated in *M* (*magnitude coupling*): if mutations with large effects along a selected axis also tend to have large effects along an *M*-orthogonal direction (with positive and negative signs canceling in covariance), selection along that axis preferentially purges large-effect mutations in the orthogonal direction, depressing its persistence below the uncoupled plateau. When the strength of this coupling varies across directions, even selection on a single axis can generate multiple low-persistence modes and a graded spectrum, so a broad spectrum does not by itself require multiple selected axes (Appendix E.4).

Returning to the *Drosophila* wing, and taking homozygous *M* as approximately proportional to additive mutational covariance, we asked whether size-only selection can explain the observed spectrum. We parameterized the strength of size–shape magnitude coupling by *κ*, with *κ* = 0 the Gaussian limit and *κ* → 1 maximal coupling within this model (Appendix E.4). The empirical wing *M* alone permits either weak or strong shadowing of shape selection by size, depending on *κ* (Fig. S6A,B). Combining *M* with *G*, however, strongly argues against size-only selection under uniform *κ*—and directly contradicts the maximal-coupling limit (*κ* → 1) that produces strong shadowing (Appendices E.4–E.5; Fig. S6). First, maximal uniform coupling (*κ* → 1) predicts identical persistence for size and shape, contradicting the much longer univariate persistence observed across all 24 shape variables (Fig. S6C). Second, under any uniform *κ*, size-only selection scales every shape direction *M*-orthogonal to size by the same factor (Appendix E.4), leaving modes 3–12 on a flat plateau inconsistent with the graded spectrum we observe (Fig. 4). To the extent that this graded spread reflects biological heterogeneity rather than estimation error, the wing spectrum points to additional filtered directions (within wing shape or in unmeasured traits), heterogeneous magnitude coupling across shape modes, or both.

## Discussion

### Mutational heterogeneity among traits creates selective redundancy

A central result of our analysis is that pleiotropic shadowing can arise not only from strong coupling between particular traits, but from heterogeneity in how mutational input is distributed across the phenotype. When the curvature of stabilizing selection is the same for all traits, mutations tend to incur larger selective costs through traits with greater mutational variance. Selection acting through these traits can substantially reduce genetic variance in traits with lower mutational variance, leaving little scope for direct selection to reduce the remaining variance further, because the mutations that survive still incur most of their fitness cost through the higher-variance traits.

Pleiotropic shadowing does not require mutational or genetic covariance. In our models it arises from three interacting ingredients. First, unequal selection-weighted mutational input: under comparable selection curvatures, mutations incur larger costs through higher-input traits, so selection on those traits filters variation in lower-input ones. Second, coupled effect magnitudes: whether through fixed pleiotropic directions at individual loci (Section 1) or non-Gaussian magnitude coupling (Section 4), mutations that have large effects on a high-input trait also tend to have large effects on the focal trait, even when varying signs leave the traits mutationally and genetically uncorrelated; combined with unequal selection-weighted mutational input, selection on the higher-input trait then preferentially purges the mutations contributing most of the focal trait’s variance. Third, distributed cost across multiple traits: even when mutational effects are independent across traits and mutational inputs are equal, mutations affecting a focal trait incur fitness costs across other selected traits, and distributing a given mean pleiotropic cost over several traits leaves fewer mutations that escape with a small total cost—both generating shadowing on its own and strongly amplifying the effect of unequal mutational input. Individually or in combination, these mechanisms can make direct selection on individual traits redundant.

Whether such individual shadowing scales into genuinely low-dimensional selection depends on how additional traits acquire their mutational variation: if new traits receive independent mutational input (with finite mean), the required dimensionality *d*_ε_ still grows linearly with trait number (albeit with a smaller slope under heterogeneous input), whereas if they mainly reflect shared developmental parameters, *d*_ε_ can saturate far below trait number even while M remains full rank. Defining dimensionality directly through this selection-relaxation criterion complements existing notions of phenotypic dimensionality. Some measures summarize how genetic or mutational variation is concentrated across trait combinations (Mezey and Houle, 2005; Hine and Blows, 2006; Kirkpatrick, 2009; Blows and McGuigan, 2015), others capture the effective complexity of the distribution of fitness effects (Martin and Lenormand, 2006; Chevin et al., 2010), and empirical genotype–fitness mappings infer the low-dimensional space of latent phenotypes governing fitness variation across environments (Kinsler et al., 2020; Ghosh et al., 2026). By asking how many selection axes are needed to preserve *G, d*_ε_ separates the dimensionality of variation from the number of selection axes required to constrain it.

Previous work has distinguished the number of measured or mutable traits from the number of phenotypic directions that directly affect fitness. Developmental integration can map many mutable parameters onto fewer optimized functions (Martin, 2014), and apparent selection on many measured traits can arise indirectly from selection on fewer correlated or unmeasured traits (Lande and Arnold, 1983; Barton, 1990; Kondrashov and Turelli, 1992). Our results identify a further distinction within the fitness-relevant phenotype itself: even when all *K* traits directly affect fitness (rank(*Q*) = *K*), structured mutational input can make selection on many directions redundant. A gap between *d*_*ε*_ and rank(*Q*) means that selection acts along more directions than are needed to account for the standing variance: relaxing selection on those excess directions would barely change *G*. Complex organisms may consequently exhibit a hierarchy:

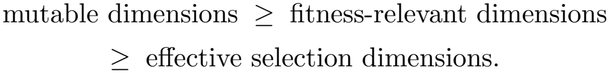

### Standing-to-mutational variance ratios measure filtering, not direct selection

Empirical comparisons of mutational and standing variance (*V*_*M*_ */V*_*G*_, or its inverse, persistence time *V*_*G*_*/V*_*M*_ ) in *Drosophila melanogaster* (Huang et al., 2016), *Chlamydomonas* (Balogun et al., 2026), the yeast metabolome (Li and Liu, 2026), and across transcriptomes (Hodgins-Davis et al., 2015) consistently find standing variance far below neutral expectations, and use *V*_*M*_ */V*_*G*_ to quantify the strength of “apparent stabilizing selection.” Under mutation–selection–drift balance, *V*_*G*_*/V*_*M*_ measures the persistence of mutations affecting a trait under their total selective cost across all traits (eq. 14). Consistent with selection acting on total selective cost across traits, multivariate comparisons using the same ratio show a roughly threefold higher median *V*_*M*_ /*V*_*G*_ for pleiotropic trait combinations than for individual component traits (McGuigan et al., 2014a), as expected if those combinations isolate mutations perturbing multiple traits simultaneously—and thus incurring larger total costs—whereas individual traits also mix in more trait-specific variation. In either case, a high *V*_*M*_ */V*_*G*_ demonstrates that the mutations affecting a trait or trait combination are strongly filtered, but does not indicate which phenotypic dimensions supply that selection, or whether relaxing direct selection on the measured trait would appreciably inflate its variance.

Cost heterogeneity among mutations further complicates quantitative inference from *V*_*M*_ */V*_*G*_. Huang et al. (2016) noted that if all mutations had the same deleterious effect, *V*_*M*_ */V*_*G*_ would equal their heterozygous selection coefficient. Yet observed median ratios in *Drosophila* (≈ 1.9 × 10^*−*3^ for organismal traits and 1.8 × 10^*−*3^ for expression traits) are roughly fivefold lower than the ∼ 10^*−*2^ mean heterozygous selection coefficient estimated for new deleterious mutations. This discrepancy does not imply weak selection. When fitness costs vary among mutations, *V*_*M*_ */V*_*G*_ in the strong-selection limit is the harmonic mean of heterozygous selection coefficients weighted by each mutation’s squared effect on the focal trait (eq. 14; Appendix E.1). Because the association between these trait-specific weights and fitness cost differs among traits, cost heterogeneity can shift *V*_*M*_ */V*_*G*_ in either direction relative to the unweighted mean selection coefficient: for fitness itself, larger effects coincide with stronger selection and heterogeneity raises *V*_*M*_ */V*_*G*_ above the mean (Charlesworth, 2015), whereas for a quantitative trait to which weakly selected mutations contribute appreciable mutational variance, those long-persisting variants dominate standing variation and pull *V*_*M*_ */V*_*G*_ well below the average selection coefficient even when typical pleiotropic costs are large. More generally, different traits sample the distribution of total fitness costs differently: a trait whose large-effect mutations tend to carry high total costs will show a higher *V*_*M*_ */V*_*G*_ than one whose effect magnitudes are weakly associated with total cost (Appendix E.1). Variation in *V*_*M*_ */V*_*G*_ across organismal or gene-expression traits can therefore reflect how a trait’s squared mutational effects covary with total selective cost, rather than differences in direct selection on the traits themselves.

### What the *Drosophila* wing reveals and leaves unresolved

In the *Drosophila* wing, mutational and standing variation are closely aligned across wing shape (Houle et al., 2017). Wing size dominates mutational input and has the shortest univariate persistence, and stabilizing selection on size alone can reproduce much of this alignment (Cai, 2026). In a recent fitness assay, Brändén and De Lisle (2026) also detected pervasive stabilizing selection on multivariate wing shape itself, but argued that much of this signal is likely apparent selection, generated by pleiotropic effects on other traits.

Our persistence spectrum analysis confirms that wing size loads primarily on the shortest-persistence directions, while shape directions span a broad, graded spectrum rather than a flat plateau. Under the assumption that homozygous *M* is approximately proportional to additive mutational covariance, the much longer univariate persistence of shape than size argues directly against maximal uniform magnitude coupling (*κ* → 1), and—to the extent that the graded spectrum across modes 3–12 exceeds sampling error—the overall pattern also argues against size-only filtering under intermediate uniform coupling. This still leaves open two broad classes of explanation (or a combination of both): additional filtered directions beyond size (within wing shape or in unmeasured traits), or size-only filtering with heterogeneous magnitude coupling between size and shape. This ambiguity reflects a general limitation of covariance data: *M* and *G* do not, in general, determine the dependence among mutational effect magnitudes, so distinct pleiotropic architectures can produce the same covariance matrices (Wagner, 1989; Chebib and Guillaume, 2022; Jiang and Pennell, 2025; Cai et al., 2026). Consequently, although combining *M* with *G* argues against maximal uniform size–shape coupling (*κ* → 1), covariance data alone still cannot pin down how strongly direct selection on wing shape is shadowed by size—because intermediate or heterogeneous coupling, selection on unmeasured traits, and the strength of direct selection on shape remain unresolved—and determining the extent of shadowing will require both data on the joint distribution of individual mutational effects and direct measurements of fitness.

## Conclusions

Our results show that the effective dimensionality of stabilizing selection is not set by the fitness landscape alone; it also depends on how the full distribution of mutational effects exposes new mutations to fitness costs across traits. Because mutations are filtered by their total fitness cost across traits, stabilizing selection can act on many fitness-relevant traits while standing genetic variation is constrained by selection along a much smaller set of filtering directions.

Three aspects of the mutational process govern this outcome. First, when mutational input is highly uneven across phenotypic directions, selection along relatively few high-input directions accounts for most selective filtering. Second, how mutational variation is shared across traits governs how dimensionality scales with complexity: adding traits with independent finite-mean mutational input still increases effective dimensionality linearly with trait number, albeit with a smaller slope, whereas effective dimensionality remains bounded when new traits mainly add readouts of shared developmental parameters. Third, higher-order dependence among individual mutational effects—such as coupled effect magnitudes—determines both how strongly selection on one direction can shadow others and what standing and mutational covariances (*G* and *M*) can reveal about the underlying selection. Our results thus point to the need to account for mutational variance and architecture when inferring which traits or trait combinations are effectively under stabilizing selection and how many dimensions of selection constrain standing variation.

## Materials and Methods

### Model

We consider a randomly mating diploid population with *K* additive quantitative traits under Gaussian stabilizing selection 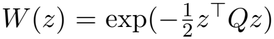 about a fixed optimum at the origin (eq. 5), where *z* is the vector of additive genotypic values for an individual. Gaussian environmental effects with covariance matrix *V*_*E*_ can be absorbed into the effective selection curvature acting on genotypic values: for phenotypic selection curvature *Q*_phen_ ≽ 0, *Q* = *Q*_phen_(*I* + *V*_*E*_*Q*_phen_)^*-*1^ (Appendix B). We work with the positive-semidefinite curvature matrix *Q* ≽ 0 rather than the conventional stabilizing-selection matrix Ω, allowing stabilizing selection to vanish along neutral directions (Martin and Lenormand, 2006); for full-rank Gaussian stabilizing selection on genotypic values, *Q* = Ω^*-*1^ (where Ω = Ω_phen_ + *V*_*E*_ absorbs environmental covariance; Lande, 1980; Chantepie and Chevin, 2020).

The deterministic, infinite-population results of Section 1 use the Gaussian allelic approximation of Lande (1980) for freely recombining loci under weak selection (Appendix A). The finite-population results of Sections 2–4 treat mutation–selection–drift balance among rare alleles at unlinked sites (infinite-sites model) in a population of effective size *N*_*e*_ with haploid genomic mutation rate *U*. Each new mutation has an additive effect vector *a* drawn independently from a zero-mean mutational effect distribution *F*, and in a population centered at the optimum experiences effective underdominance with selection coefficient *s* = *a*^*⊤*^*Qa* (heterozygous fitness cost *s*/2 when rare; Robertson, 1956; Simons et al., 2018). The equilibrium additive genetic covariance matrix is then *G* = 4*N*_*e*_*U* E_*F*_ [*aa*^*⊤*^*h*(*N*_*e*_*a*^*⊤*^*Qa*)], where *h*(*c*) is a new mutation’s expected cumulative contribution to heterozygosity (before loss or fixation) at population-scaled selective cost *c* = *N*_*e*_*a*^*⊤*^*Qa*, relative to that of a neutral allele (eq. 7; Appendix B). The selection-relaxation identities require only that h be decreasing; closed-form derivations use the stochastic house-of-cards (SHC) approximation *h*_SHC_(*c*) = 1/(1 + *c*) in eq. (7).

### Measures of shadowing and effective dimensionality

We used the marginal variance depletion Δ_*Y*_, depletion under direct selection alone 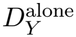(eq. 6), and effective dimensionality *d*_*ε*_ (eq. 10) for reduced selection matrices 0 ≼ *Q*_*S*_ ≼ *Q* holding *F, U*, and *N*_*e*_ fixed. For each collective relaxation, we computed the maximum directional variance inflation as *θ*_max_ − 1, where *θ*_max_ is the largest generalized eigenvalue of *G*(*Q*_*S*_)*u* = *θG*(*Q*)*u*. In the twelve-trait collective-relaxation simulations (Fig. S2C), we additionally reported the mean relative variance inflation across the relaxed axes.

### Numerical evaluation of analytical predictions

We obtained the exact diffusion solution *h*_D_(*c*) for effective underdominance from the sojourn-time density (Green’s function) of the diffusion process (Robertson, 1956; Ewens, 2004; Simons et al., 2018; Appendix G) and tabulated it by numerical quadrature (validated against single-locus Wright–Fisher simulations in Appendix G). Expectations under *h*_D_ were evaluated by interpolation from this table, and closed-form SHC expressions were cross-checked against Monte Carlo integration over *F* . For models with independent, continuously distributed mutational effects under SHC, the expectations *v*_*r*_ and *g*_*j*_ in eq. (11) were evaluated by one-dimensional quadrature using the Laplace transforms of squared Gaussian or double-exponential (Laplace) mutational effects (Appendix D.1), and *d*_*ε*_ was obtained by binary search over *r*. Under *h*_D_, the same expectations were estimated by Monte Carlo integration over 1–2 × 10^6^ sampled mutations.

For the Section 3 scaling analyses (Fig. 3), we evaluated *d*_0.1_ under SHC across 100 independently sampled sets of mutational variances (each of *K* = 100 traits) for the floor and fixed-mean lognormal models (Fig. 3B), and across 10 replicate trait sequences for each distribution of mutational variances among independent traits, evaluating each sequence at increasing *K* by taking its first *K* traits up to *K* = 5,000 (Figs. 3C and S3A). For the shared developmental-parameter model (Σ_*m*_ ∝ Ψ Ψ ^*⊤*^ + *η*^2^I, with entries of Ψ drawn independently from *N* (0, 1/*P*)), we computed the eigenvalues of *N*_*e*_*Q*Σ_*m*_ directly up to *K* = 2,000 across four realizations of Ψ and used them to evaluate d_0.1_ via eq. (11) by one-dimensional quadrature (Appendices D.1, D.4).

### Individual-based simulations

All individual-based simulations modeled a population of *N* diploid hermaphrodites with non-overlapping generations (taking *N*_*e*_ = *N* in analytical comparisons). All populations were initially monomorphic at the phenotypic optimum. Individual genotypic values 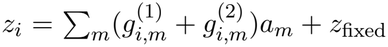 were computed each generation from the two haplotypes 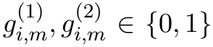 indicating the presence of the derived allele at segregating site *m* with effect vector a_*m*_) plus the accumulated homozygous effects (2*a*_*m*_) of fixed derived alleles in *z*_fixed_. To produce *N* diploid offspring, 2*N* parents were sampled with replacement in proportion to fitness 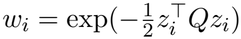 (allowing selfing at rate ≈ 1/*N* ). Each parent transmitted one gamete formed by free recombination, drawing alleles independently with equal probability from its two haplotypes, and each gamete received a Poisson(*U*) number of new mutations at unique sites, with effect vectors drawn independently from *F* . Lost alleles were removed from the segregating set, whereas fixed derived alleles were absorbed into *z*_fixed_ (adding 2*a*_*m*_), allowing fixations to shift the population mean while stabilizing selection continued to act on deviations from the fixed optimum.

The twelve-trait simulations of Section 2 used *N* = 10^4^ and *U* = 0.002 with independent Gaussian mutational effects 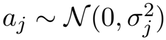 (and independent Laplace effects of the same variances to test sensitivity to the shape of the mutational effect distribution; Appendix C.3); in the baseline architecture 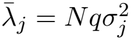 equal to 100 for four traits and 5 for eight), the mean selection coefficient of a new mutation was E[*s*] = E[*a*^*⊤*^*Qa*] = 0.044 (mean heterozygous fitness cost 0.022). For one representative trait with high mutational variance (a large-input trait) and one with low mutational variance (a small-input trait), we simulated full selection (*Q*), single-trait relaxation (*Q* − *Q*_*j*_), focal-trait selection alone (*Q*_*j*_), and a neutral reference (*Q* = 0), holding *N, U*, and *F* fixed across selection regimes. To vary the mutational variance ratio *ρ* between large- and small-input traits (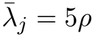 for the four large-input traits), we simulated *Q* and *Q* − *Q*_*j*_ for a small-input trait at *ρ* = 1, 4, and 40 (in addition to the baseline *ρ* = 20). Each replicate population was simulated for 12*N* generations, with the first 2*N* discarded as burn-in and *G* recorded every 10 generations; for the more slowly equilibrating neutral and single-trait-selection runs, whose equilibration timescale under drift is of order 2*N* generations, we discarded the first 6N generations. Stationarity was verified by comparing the first and second halves of the post-burn-in sampling window. Depletion under direct selection alone 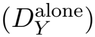 was computed relative to the neutral mutation–drift expectation 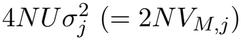 after burn-in, simulated neutral variance averaged 0.98 ± 0.03 (SE) times this expectation. We ran eight replicate populations for baseline regimes with selection on at least eleven traits and four for all other selection regimes, averaging variances over time within each replicate (and across exchangeable traits) and estimating standard errors across replicates using the delta method for ratios.

Using the same Wright–Fisher simulation protocol (*N* = 10^4^, *U* = 0.002, 12*N* generations, discarding the first 2*N* generations in full-selection runs and 6N in reduced-selection runs), we ran four replicate populations for two additional twelve-trait comparisons. To vary the number of filtering directions at fixed expected total pleiotropic cost, every trait had baseline mean scaled cost 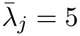 and an additional mean scaled cost of 380 was divided equally among *m* = 1, 2, or 8 traits (in addition to *m* = 4 in the baseline model); we simulated *Q* and *Q* − *Q*_*j*_ for a small-input trait. For collective relaxation in the baseline model, we retained selection on only the four large-input traits, computing variance inflation relative to the full-selection runs. Additional simulation tests of symmetric and rotated architectures, doubled selective costs, and recurrent mutation under a continuum-of-alleles model are described in Appendices D.2, D.5, E.2, and G.

### Persistence spectrum and *Drosophila* wing analysis

Generalized eigenvalues of *G* relative to *M* (eq. 15) for the *Drosophila* wing were computed from the restricted maximum-likelihood (REML) estimates of outbred *G* and homozygous *M* for wing size and 24 Procrustes shape variables (Houle et al., 2017) within the subspace spanned by the *k* leading eigenvectors of *M* (*k* = 12 in the main text; *k* = 6–18 in Table S1, alongside a robustness analysis using heterozygous *M* at *k* = 8 in Appendix E.5). The proportion of wing-size mutational variance accounted for by mode *j* is 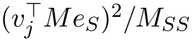 under the normalization 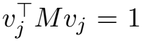, where *e*_*S*_ is the unit coordinate vector for wing size. Sampling uncertainty was assessed using 300 Wishart draws of (*G, M*) for each null model (proportional *G* ∝ *M* or size-only filtering with a flat residual persistence spectrum) and combination of degrees of freedom (Appendix E.5). Theoretical Gaussian-benchmark persistence spectra were evaluated as *τ*_*j*_ = 2*N*_*e*_*g*_*j*_ (Appendix E.2; Fig. S4C). To test how size-mediated shadowing and persistence ratios depend on mutational architecture at fixed empirical homozygous *M*, we constructed a family of mutational effect distributions indexed by uniform size–shape magnitude coupling *κ* ∈ [0, 1] while preserving the empirical mutational covariance *M* (setting 2*U* = 1 without loss of generality, so that Cov(*a*) = *M*; Appendices E.4–E.5). For each *κ*, we evaluated univariate persistence ratios analytically (Appendix E.4) and marginal variance depletion Δ_*Y*_ along shape axes by Monte Carlo integration over 10^6^ draws across the 18 well-resolved principal axes of shape mutational variation (Table S2; Fig. S6).

## Data Availability Statement

The *Drosophila melanogaster* wing covariance matrices (*G* and *M*) analyzed here were previously published by Houle et al. (2017). Code for individual-based simulations and empirical analyses is available at (GitHub link to be added).

